# Host-specific variation in the faecal culturome and microbiome of healthy cats and dogs

**DOI:** 10.64898/2026.12.10.772943

**Authors:** Laura Chatterley, Zoe Lonsdale, Julie Croft, Laura Carvel-Miller, Luisa Orsini, Stephen Kissane, Gregory C. A. Amos, Anthony Hilton

## Abstract

The gut microbiome plays a critical role in host health, digestion and immunity amongst other things. Currently, cats and dogs are widely assumed to have similar gut microbiome compositions and therefore often receive similar veterinary care. This study, therefore, aimed at characterising the healthy canine and feline gut microbiome. This was achieved by implementing a combined approach of culturomics and microbiome analysis. Significant host-specific differences in the gut microbiome were found using both approaches. Notably, there was no overlap between the gut microbiome composition of either host species when assessing beta diversity measures. Feline faecal samples showed greater variation within alpha diversity measures, than canine faecal samples. This study also uncovered the influence of 16S rRNA hypervariable region selection for microbiome analysis of canine and feline faeces. Comparing hypervariable regions V4 and V1-V2 resulted in considerable differences in the number of genus-level assignments made and alpha diversity measures, with the V1-V2 reads identifying more taxa and elucidating more variation in diversity estimates. This study revealed substantial host-specific differences in the canine and feline gut microbiome. Through the amalgamation of findings resulting from culturomics and microbiome analysis, this study provides a comprehensive insight into the complexity of the companion animal gut microbiome and provides a better understanding of the requirements for host-specific veterinary care.

## Introduction

Cats and dogs are the principal companion animals of humans, playing a key role in their mental (Brooks *et al.,* 2018) and even physical (Hodgson and Darling, 2011) health. As a result of this, research into companion animal gut microbiome is increasing, despite being significantly behind the current state of knowledge for humans and even livestock animals. The gut microbiome is a highly dense, complex, and metabolically active part of the mammalian body and is linked to innumerable aspects of host health. As it is so impactful on host health, understanding the composition of a healthy gut microbiome can enable researchers to better understand disease states and the treatments needed to reset a healthy gut microbiome. Often, principles found through research into other mammals are applied to cats and dogs assuming the impact would be replicated regardless of the change in host-species. This includes treatments such as faecal microbiota transplant (FMT) which is regularly used in humans (Sugita *et al.,* 2019; Alves *et al.,* 2023; Rojas *et al.,* 2023; Reisinger *et al.,* 2024; Karra *et al.,* 2025). However, this is unlikely the case due to differences in diet, nutritional requirements and host-genetic factors among other things, cats and dogs may have very different gut microbiome compositions. Furthermore, the large majority of current studies examining the canine and/or feline gut microbiome focus on animals in some form of disease state such as those with diarrhoea (Bai *et al.,* 2023a; Bai *et al.,* 2023b), inflammatory bowel disease (Xu *et al.,* 2016; Drut *et al.,* 2024; Xie *et al.,* 2026) and other clinical symptoms (Sung *et al.,* 2022; Miller et al., 2023; Toresson *et al.,* 2023). It is difficult to draw accurate and meaningful conclusions from clinical data without first comprehensively characterising the composition of a healthy gut microbiome in the relevant host species.

A healthy gut microbiome in cats and dogs has previously been described to resemble that of humans, being predominantly colonised by Bacteroidetes and Firmicutes. However, recent metagenomic genome discovery efforts suggest the microbiome of pets could be distinct, with vast numbers of new genomes discovered in canines, many of which corresponding to the most abundant species in the gut (Castillo-Fernandez *et al.,* 2026). Across dogs and cats at a broad classification level the most common phyla of bacteria present in the cat and dog gut includes: Firmicutes, Bacteroidetes, Actinobacteria, Proteobacteria and Fusobacteria; (Deng and Swanson, 2015). These encompass a wide range of genera, but the most commonly identified include *Lactobacillus, Ruminococcus, Blautia, Clostridium, Catenibacterium, Bacteroides, Prevotella, Bifidobacterium* and *Fusobacterium* (Garcia-Mazcorro and Minamoto, 2013). Proteobacteria such as *Escherichia*, *Salmonella* (Garcia-Mazcorro *et al*., 2011, Moon *et al*., 2018), *Campylobacter* and *Helicobacter* (Moon *et al*., 2018; Rossi *et al*., 2008), along with other Firmicutes; *Enterococcus* and *Streptococcus* (Handl *et al*., 2013), Masuoka *et al*., 2017a; Masuoka *et al*., 2017b) are also common members of the faecal microbiome in cats and dogs. There are noteable differences between the gut microbiomes of cats and dogs. Firstly, the microbial load of the small intestine is higher in cats than dogs on average (Wallis *et al*., 2017), particularly in the duodenum. Cats have also been reported to have significantly higher diversity within their microbiome than dogs (Handl *et al*., 2011; Jha *et al*., 2020). In fact, at the genus level an elevation in the relative abundance of 15 bacterial genera including: *Bifidobacterium, Collinsella, Faecalibacterium, Peptococcus, Peptostreptococcus*, and *Ruminococcus* has been reported. Conversely, in dogs there were greater numbers of *Enterococcus*, *Fusobacterium*, *Megamonas* and a genus of Clostridiales: *SMB53* (Jha *et al*., 2020). Also, it is important to bear in mind that while the composition of the gut microbiome is relatively similar between cats and dogs at higher classification levels, there can be a greater level of variation at finer taxonomic levels. Therefore, in order to provide the best veterinary and dietary care for companion animals, it is important to first understand the composition of a healthy gut microbiome in each host species.

The ‘culturome’, or ‘cultivable microbiome’, by definition is the proportion of microorganisms present within the microbiome that it is possible to culture. Culturomics, the methods used to characterise the culturome, were first developed in 2012 (Lagier *et al*., 2012). There are many reasons that it is important to consider the culturome when assessing the gut microbiome. Firstly, if therapeutic manipulation or target is the intended outcome of the research then it is important to possess the specific bacterial strain in order to carry out biochemical, phenotypical and antimicrobial resistance analysis (Rettedal *et al*., 2014; Amrane *et al*., 2018). Furthermore, culture can lead to the identification of novel microorganisms that microbiome analysis may be unable to capture due to this novelty and primer specificity (Fouhy *et al*., 2016; Bukin *et al*., 2019). The influence of the microbiome on host metabolism is an area of growing interest. In order to assess this, it is necessary to understand which microorganisms present within the microbiome are actively metabolising and carry out phenotypic characterisation to provide a deeper understanding of these complex relationships. Currently, there is very little research into the culturome of the mammalian gut but this is an area of interest that is re-emerging after high-throughput sequencing (HTS) technologies have taken centre stage for a number of years. There are no studies to date assessing the culturome of the canine or feline gut.

The 16S rRNA gene includes nine different hypervariable regions that possess lower levels of conservation between closely related microorganisms which allows for more accurate level of identification. There have been notable differences in previous research highlighting the impact of hypervariable region selection on the accuracy of the results obtained (Bukin *et al.,* 2019; Johnson *et al.,* 2019; Pinna *et al*., 2019, Youssef *et al.,* 2009). The most commonly used hypervariable region in microbiome studies at present is the V4 region. Sequencing of the V1-V2 hypervariable regions has previously been shown to provide the highest resolution, sensitivity and specificity when compared to other combinations of hypervariable regions (López-Aladid *et al.,* 2023). Johnson *et al.,* (2019), also observed the V1-V2 combination of hypervariable regions to classify more reads than the V4 region alone. Therefore, this current study aims at comparing the taxonomic assignments made when analysing the canine and feline faecal microbiome using the V4 and V1-V2 hypervariable regions.

There have been considerable discrepancies between culturomics analysis and microbiome analysis. Initial culturome studies did not possess the scale of discovery of metagenomic analysis and resulted in just a 10% overlap in taxonomic classifications. They were also specifically limited at isolating anaerobic bacteria (Abdallah *et al.,* 2017). Diakite *et al*., (2019) found that on comparing results obtained via culturomics and metagenomics analysis from eight healthy human faecal samples an overlap of only 24% was seen at the species level of identification. Furthermore, there were more species identified only by culturomics analysis than metagenomic. Culturome analysis captures higher bacterial richness at the species level and so carrying out metagenomic or amplicon sequencing analysis alone could result in an underestimation of such. This highlights the importance of culturomics in ensuring the identification of as many organisms as possible and that a methodology combining the two approaches will result in the most accurate microbiome analysis.

As so little is currently understood about the culturome of the canine and feline gut and the differences between the healthy gut microbiome in cats and dogs, this study aimed to investigate these differences. This was achieved by using a selection of selective and differential media to assess the populations of different target genera within the culturome and employing Illumina amplicon sequencing of the V4 and V1-V2 regions of the 16S rRNA gene. Following this, the impact of hypervariable region selection on the resulting analysis was also assessed.

## Methods

### Canine and feline cohort

All animals involved in this study were housed at Waltham Petcare Science Institute (Waltham on the Wolds, Leicestershire). Prior to faecal collection ethical approval for this study was obtained through the Waltham Animal Welfare and Ethical Review Body (AWERB) PPMID: 67957. All animals involved in this study were six weeks clear of any antibiotic treatment, two weeks clear of wormer medication and vaccinations, and on no gastrointestinal medication for the duration of the study. Faecal samples were collected from adult Labrador retrievers and adult domestic shorthair cats between one and a half and seven years old of mixed sex. Data concerning each animal’s diet was recorded the week prior to and the week of sample collection. Dogs were kept on a commercially available dry food appropriate for their life stage and dietary requirements. Cats were kept either on a commercially available dry diet, commercially available wet diet or a wet/dry rotation. For all dogs involved in this study, body weight and body condition scores were also recorded on the week of sample collection. Canine weights ranged from 22.8 to 32.9kg, with the median being 26.3kg. A total of 50 samples were included in this study, 25 canine and 25 feline faecal samples. Of the 25 canines included in this study 12 were male and 13 were female. Of the 25 felines included in this study 14 were male and 11 were female.

### Sample collection

Samples were collected immediately after defecation by staff at Waltham and then shipped to Aston University at room temperature where all faecal processing was carried out. Faecal scores based on the consistency of the samples, were recorded for each individual along with defecation time. Samples were collected into small plastic bags and transported in cryogenic storage boxes (Nalgene, USA) for protection. Laboratory processing of samples was initiated within six hours of defecation.

### Faecal processing

Upon receipt in the laboratory a core sample was taken from each faecal sample and manually homogenised using a sterile L-shaped spreader (Greiner Bio One, UK). A subsample of the core was stored in Performabiome tubes (DNAgenotek, Canada) at −20°C to be utilised for Illumina amplicon sequencing downstream. The remaining sample was then weighed and diluted in sterile PBS (Oxoid, UK). For the canine samples, these were diluted 1:10, for felines 1:5 due to decreased faecal content. This was then homogenised using a Stomacher (Seward sees 7500th Stomacher, Seward, UK) for 2 minutes at 230 RPM and the resultant slurry used for serial dilutions. Dilutions were plated by inoculating the agar plate with 100µl onto the surface and then spreading using a sterile L-shaped spreader. All dilutions were plated in duplicate. The table below describes the culture conditions used in this study.

Following incubation, microbial abundance was assessed for each media type and incubation condition by selecting the lowest dilution with the growth of 10-300 colonies. Results were expressed in colony forming units (CFU)/g (wet weight). To assess the microbial diversity, five colonies were selected at random from a single plate of each media type for each individual and passaged onto non-selective media. Extraction of genomic DNA was then performed for these samples that were then submitted to Sanger sequencing of the PCR amplified16S rRNA gene.

### DNA extraction, PCR amplification and Sanger sequencing

A Chelex 100 (Sigma-Aldrich, Germany) DNA extraction protocol was followed in order to identify each isolate via sequencing. A 5% slurry of Chelex 100 was first prepared aseptically, then a sterile loop (Greiner Bio One, UK) was used to collect a loop-full of the bacterial isolate and inoculate 100µl of the 5% Chelex slurry. This was then vortexed (SciQuip Vortex Mixer, UK) for 30 seconds or until in solution. Solutions were then heated to >98°C for 10 minutes using the SensoQuest Labcycler (Germany). Samples were then centrifuged (Meadowrose Scientific, UK) for 5 minutes at 7,000 RPM and the supernatant removed making sure no Chelex 100 beads were transferred. The extracted DNA was then used for PCR amplification of the 16S rRNA gene using 27f (5’-AGAGTTTGATCMTGGCTCAG-3’) and 1492r (5’-TACGGYTACCTTGTTACGACTT-3’) universal primers. The PCR protocol below was performed using SensoQuest Labcycler (Germany): initial activation step of 95°C for 15 minutes, 35 cycles of; denaturing step at 95°C for 1 minute, annealing step at 50°C for 1 minute, and extension at 72°C for 1 minute then a final extension step of 72°C for 10 minutes. The PCR product was assessed using gel electrophoresis after running for 30min at 400mA, 100v on a 1% agarose gel stained with ethidium bromide and visualised using a gel doc (Bio-Rad Laboratories, California, USA). The resulting image was used to ensure successful and specific amplification of the desired gene by comparing the sample bands to that of a 1kb DNA ladder (New England Biolabs, Massachusetts, US). The PCR product was also quantified according to band intensity in comparison to the ladder of known concentration. Samples were then transferred to 96-well plates, diluted as required and submitted for PCR clean-up and Sanger sequencing of the 16S rRNA gene via an external commercial service (Eurofins Genomics, Germany). Sequences were analysed using FinchTV (version 1.4) software using Applied Biosystems Chromatogram (abi) files and identified using NCBI Basic Local Alignment Search Tool (BLAST) nucleotide search (https://blast.ncbi.nlm.nih.gov/Blast.cgi). Identification was made based on the selection of the best hit with the highest maximum score, query cover, expected value and percentage identity.

### Faecal DNA extraction, library preparation and Illumina amplicon sequencing

Total faecal DNA was extracted using the Qiagen DNeasy PowerSoil Pro kit (Qiagen, UK) following manufacturers guidelines from samples stored in Performabiome tubes. Concentration and quality of extracted DNA was assessed using a NanoDrop 1000 Microvolume Spectrophotometer (Thermo Scientific, USA). Samples were then submitted for Illumina amplicon sequencing of two different hypervariable regions of the 16S rRNA gene; V4 and V1-V2. The V4 region was amplified using the universal primers 515F (5’-GTGCCAGCMGCCGCGGTAA-3’) and 806R (5’-GGACTACHVGGGTWTCTAAT-3’) and the V1-V2 region of the 16S rRNA gene was amplified via PCR using the universal primers 27F (5’-ACACTCTTTCCCTACACGACGCTCTTCCGATCTNNNNNAGAGTTTGATCMTGGCTCAG-3’) and 338R (5’-GTGACTGGAGTTCAGACGTGTGCTCTTCCGATCTTGCTGCCTCCCGTAGGAG-3’). The library was prepared and sequenced by EnviSion Environmental BioSequencing and BioComputing at the University of Birmingham (https://www.envision-service.com). Amplicon sequencing was conducted on Illumina MiSeq v3 (Illumina, USA) and received as demultiplexed paired-end reads.

### Bioinformatic analysis

Demultiplexed paired-end reads were received as FASTQ files and analysed using a DADA2 pipeline (Callahan *et al.,* 2016) in order to generate amplicon sequencing variant (ASV) tables. Prior to the implementation of the DADA2 pipeline, reads were first separated by primer sequence and the primers removed using the *Cutadapt* package (Martin, 2011). From this point onwards the two different amplicons were treated as two separate datasets and analysed independently following the same DADA2 pipeline. The read quality profiles were inspected and reads filtered and trimmed based on visualised quality for the forward and reverse reads with a quality score of 20 accepted as a minimum. The maximum expected errors allowed for the trimming step was set as 2. Next the error rates were investigated and plotted. Sample inference was then implemented to identify the number of reads and the amount of which were unique. Paired reads were then merged such that the forward and reverse reads were merged into one file. For the V1-V2 region, as the reads were non-overlapping, these reads were merged by concatenating the forward and reverse reads by inserting a 10 N (NNNNNNNNNN) spacer between them. A sequence table was then constructed and chimeras removed. Finally, taxonomy was assigned using the Silva database (Version 132 SSU) (Pruesse *et al.,* 2007; Quast *et al.,* 2013) to the genus level for each ASV. The output from the DADA2 pipeline was explored using the *Phyloseq* package (McMurdie and Holmes, 2013).

### Statistical analysis

Welch two sample t-tests were used to evaluate the difference in abundance of each cultured bacterial population between canine and feline faecal samples. This was carried out in *R* version 4.0.4 (https://www.R-project.org/).

Diversity within the microbiomes was then explored. Alpha diversity was assessed using Shannon and Simpson indices with plots separated by host species. Unsupervised multivariate analysis was implemented using Bray-Curtis measure of dissimilarity on the calculated proportions of each genus. Plots were then used to visualise any differences in the variation between host species. Permutational analysis of variance (PERMANOVA) analysis was used to assess the differences in the composition of the canine and feline faecal microbiome using the *vegan* package in *R* (Oksanen *et al.,* 2022). Partial least squares discriminant analysis (PLSDA) was used as a supervised multivariate analysis using the *mixOmics* package in *R* (Rohart *et al*., 2017). This was conducted on the logit transformed alternative proportions. Alternative proportions were calculated using the following equation in order to allow for the log transformation of samples with a zero-count: Alternative proportion = (Count + 2) / (Total + 4). Following PLSDA, the loading weight of each genus was ranked and plotted as a bar plot for component 1.

## Results

### Culturomics

All faecal samples received were cultured on the media panel described (Table 1). From the resulting growth, abundances were enumerated and expressed as CFU/g (wet weight) for each agar type. The counts from each selective agar were assumed to belong to the corresponding genera before identification via sequencing therefore the abundances described are presumptive. For ten feline faecal samples no growth was detected on the *Lactobacillus* specific media.

**Table 1.**
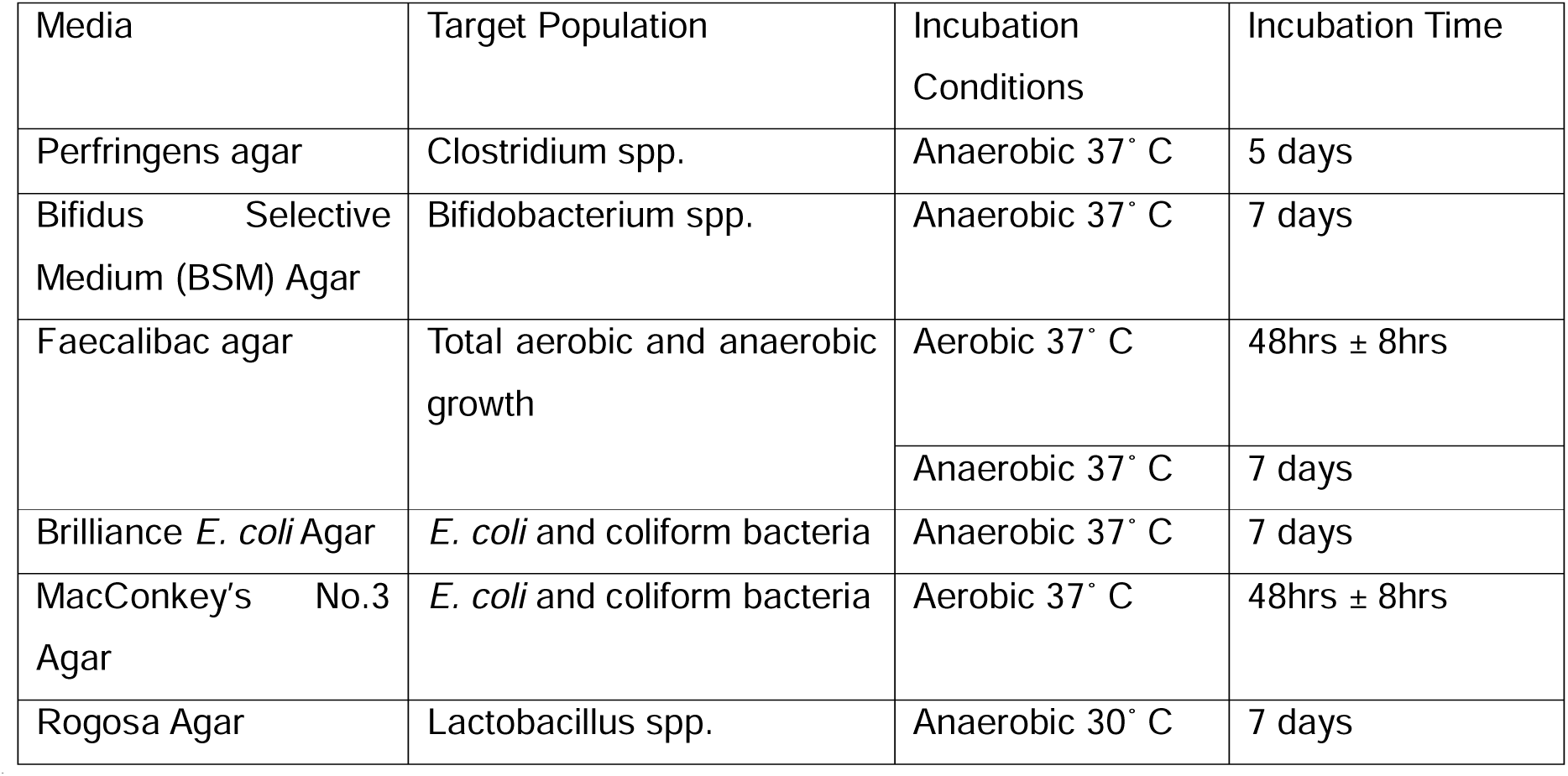
Media panel and incubation conditions used to assess the canine and feline faecal culturome.

**Figure 1.**
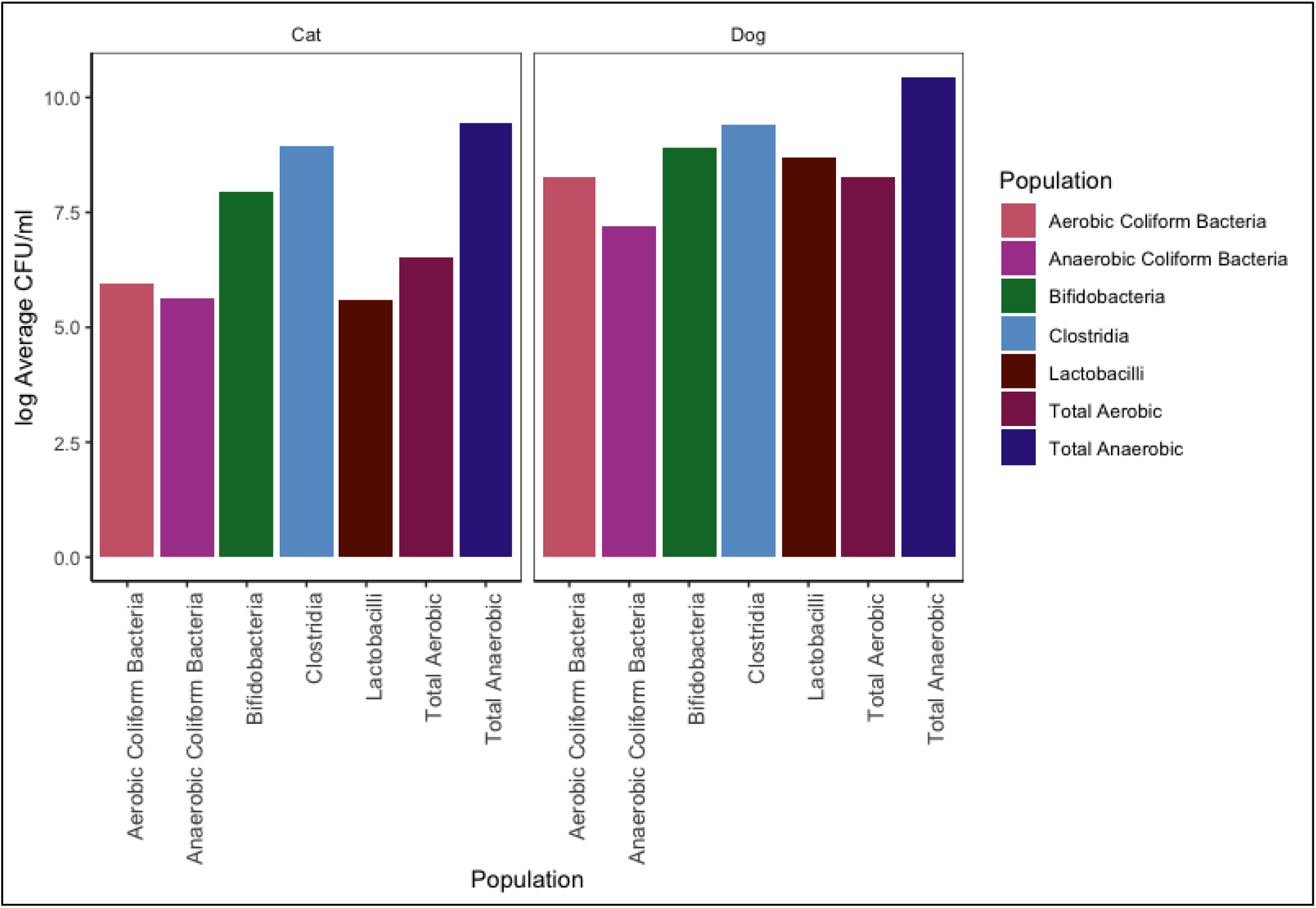
Presumptive abundance of target bacterial populations in the canine and feline faecal culturome expressed as CFU/ml. Data are separated by which host species they originated from.

Faecalibac agar was incubated aerobically in order to assess the total aerobic populations of bacteria present in canine and feline faeces. There was a significant difference in the abundance of total aerobic bacteria populations between canine and feline faecal samples (t(25.78)= −4.23, p<0.01). While there were individuals for which abundances were similar regardless of host species, the mean abundance of aerobic bacteria isolated from canine faeces (4.31×10^8^ CFU/ml; Fig 2) was roughly 2-log higher than that found in feline faeces (2.78×10^7^ CFU/ml; Fig 2). Anaerobic incubation of Faecalibac agar was also used to assess the total anaerobic bacteria population within canine and feline faecal samples. There was a significant difference in abundance of total anaerobic bacteria between cats and dogs (t(25.29)= −10.45, p<0.01). The mean abundance of anaerobic bacteria isolated from canine faeces (3.17×10^10^ CFU/ml; Fig 2) was roughly 1-log greater than that of feline faeces (3.40×10^9^ CFU/ml; Fig 2). Despite the population of total anaerobic bacteria being less abundant in feline faecal samples than canine, these were still the most abundant population within both canine and feline faeces. Total aerobic bacteria were significantly less abundant than anaerobic bacteria in both cats (t(21.13)= −11.92, p<0.01) and dogs (t(28.45)= −14.87, p <0.01). The abundances for all presumptive genera were higher in canine faeces than feline, only excluding aerobic *E. coli* and total coliform bacteria isolated from MacConkey’s agar.

**Figure 2.**
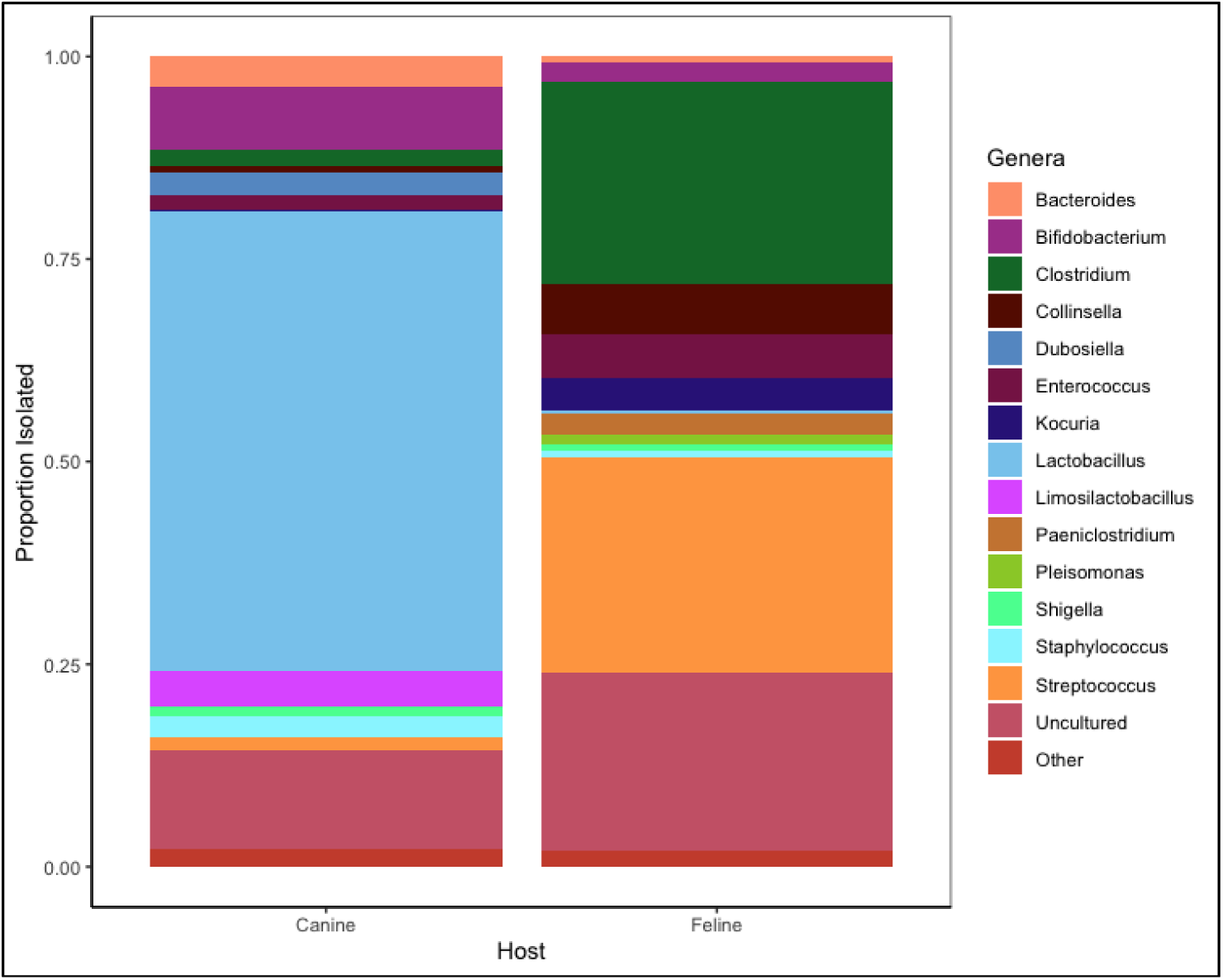
Bacterial genera isolated from canine and feline faeces identified using Sanger sequencing of the 16S rRNA gene. Any organisms with just one isolate across both host species have been grouped into “Other”. The genus Escherichia has been excluded from this figure in order to better observe the bacterial diversity isolated from cats and dogs

Rogosa agar was also incubated under anaerobic conditions in order to encourage the growth of the *Lactobacillus* populations present within the canine and feline faecal microbiome. There was a significant difference between the abundance of presumptive *Lactobacillus* populations in canine and feline faeces (t(23.01)= −3.19, p<0.01). For presumptive Lactobacilli, the mean abundance for canine faeces (1.20×10^9^ CFU/ml; Fig 2) was 2-log higher than feline faeces (1.23×10^7^ CFU/ml; Fig 2). Anaerobic incubation of BSM was used to cultivate the *Bifidobacterium* species present within the canine and feline faecal microbiome. There was a significant difference between the abundance of presumptive *Bifidobacterium* populations in canine and feline faeces (t(46.72)= −4.52 p<0.01; Fig 2). The mean abundance of presumptive Bifidobacteria was roughly 1-log higher for canine (1.28×10^9^ CFU/ml) and feline faeces (3.55×10^8^ CFU/ml; Fig 2).

Perfringens agar was incubated anaerobically to encourage the growth of *Clostridium* species present within the canine and feline faecal samples. There was a significant difference between the abundance of presumptive Clostridia isolated from canine and feline faeces (t(31.33)= −2.84, p<0.01; Fig 2). The mean abundance of presumptive Clostridia was relatively similar for canine (3.50×10^9^ CFU/ml) and feline faeces (1.40×10^9^ CFU/ml; Fig 2).

MacConkey’s agar was incubated aerobically to encourage the growth of all aerobic coliform bacteria present within the faecal samples tested. Aerobic growth of presumptive *E. coli* and total coliform bacteria was the only bacterial population assessed for which there was no significant difference between the abundances isolated in canine and feline faeces (t(37.86)= −0.25, p=0.81; Fig 2). The mean abundance of presumptive aerobic total coliform bacteria and *E. coli* was relatively consistent regardless of host species (Mean abundance for canine faeces: 6.08×10^6^ CFU/ml and feline faeces: 5.47×10^6^ CFU/ml; Fig 2). Brilliance *E. coli* agar was incubated anaerobically to encourage the growth of anaerobic and facultative anaerobic coliform populations within the canine and feline faecal samples. There was a significant difference between the abundance of presumptive total coliform bacteria and *E. coli* populations in canine and feline faeces (t(24.96)= −2.61, p<0.05). The mean abundance for anaerobic total coliform bacteria and *E. coli* isolated from feline faeces (6.59×10^6^ CFU/ml; Fig 2) was approximately 1-log lower than for canine faeces (5.73×10^7^ CFU/ml; Fig 2).

In order to characterise and identify the species that were successfully cultured, five colonies were selected at random for each individual host and from each media type with successful growth. This resulted in the generation of 1615 bacterial isolates. Of the 1520 isolates sent for sequencing following DNA extraction and PCR amplification, a total of 1264 isolates were successfully identified, 603 from feline and 661 from canine faeces. Excluding previously uncultured strains, there was a total of 76 species of bacteria isolated across the media panel, representing 32 genera (Fig 2).

*Escherichia* was the most abundant genera isolated in this study, and equated to roughly 42% of all isolates, and constituted 48% of all feline isolates and 36% of all canine isolates. The second most abundant genera varied between canine and feline faeces. In canines this was *Lactobacillus* accounting for 33% of all canine isolates. In felines however, *Streptococcus* was the second most abundant genera accounting for 12% of all feline faecal isolates. *Clostridium* was the next most abundant genera in feline faeces contributing 11% of all feline faecal isolates (Fig 2).

The abundance and diversity of Lactobacilli differed greatly between canine and feline faecal samples (Fig 3). Only one isolate of *Lactobacillus johnsonii* was successfully identified in one feline faecal sample. In canines however, there was a distribution of 7 different species of Lactobacilli equating to 230 isolates. *Lactobacillus johnsonii* was the most abundant species accounting for 37% of all canine *Lactobacillus* isolates. *Lactobacillus reuteri* (27%) and *Lactobacillus animalis* (18%) were the next most abundant species in this population. A total of eight different species of Bifidobacteria were identified in this study, with two species also having two different sub-species identified. The most commonly isolated *Bifidobacterium* species in this study was *Bifidobacterium animalis* which was found to have two sub-species; *B. animalis subsp lactis* which was the most abundant subspecies and accounted for 33% of Bifidobacteria isolated from canine faeces, and *B. animalis subsp animalis* that was found just once in canine faeces. *Bifidobacterium pseudolongum* was the second most abundant species of Bifidobacteria isolated in the canine faecal microbiome and made up 26% of all Bifidobacteria isolated from canine faeces. The most abundant species of *Bifiobacterium* isolated from feline faeces was *Bifidobacterium pullorum subsp gallinarum* that accounted for 73% of Bifidobacteria isolated in feline faeces (Fig 3).

**Figure 3.**
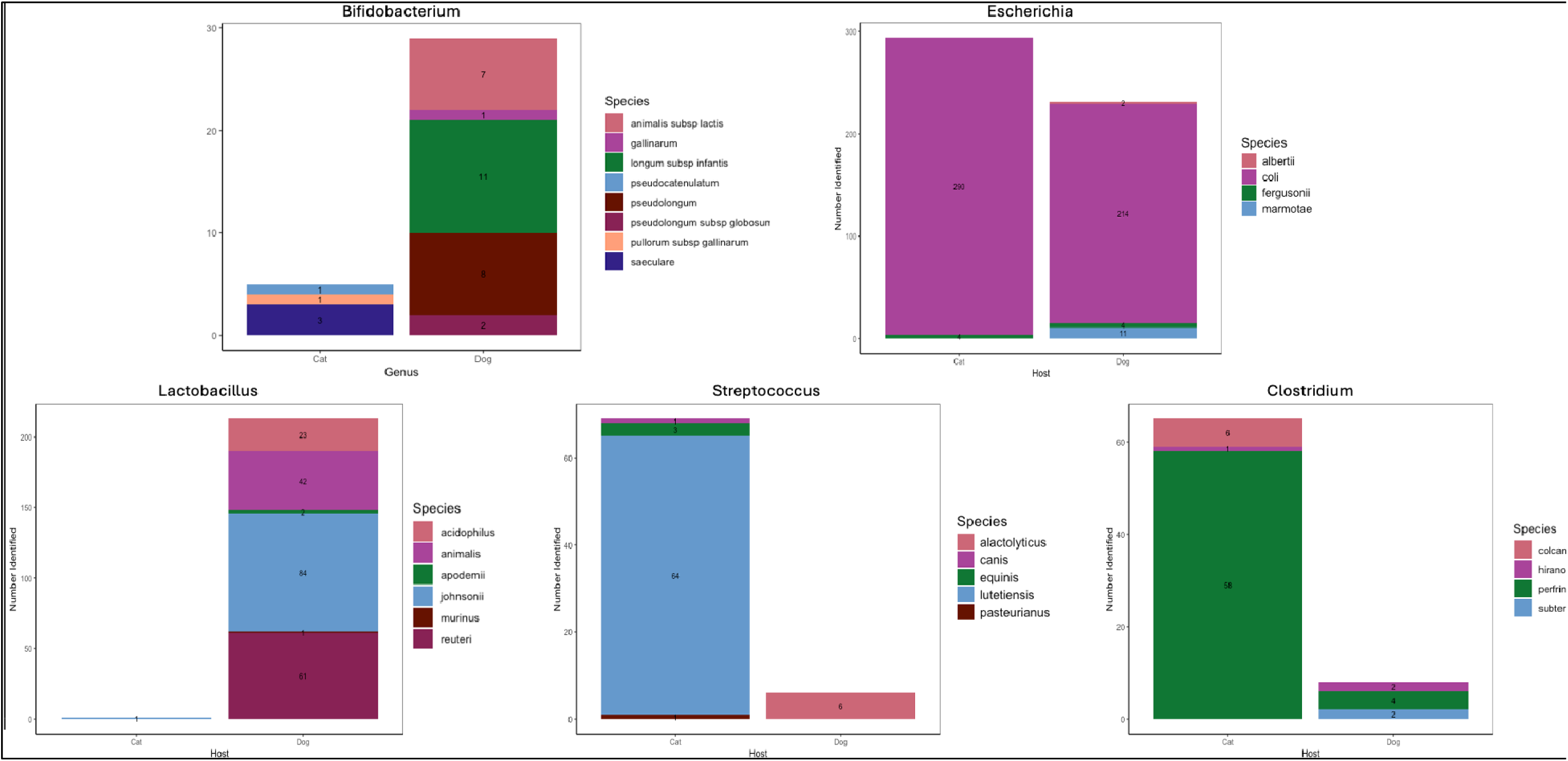
Species-level diversity of key bacterial populations successfully isolated from the canine and feline faecal culturome. Data is separated by bacterial genus and abundances are s for samples originating from cats or dogs. Numbers represent the total number of times each species was isolated across all samples from each host sp

In total, 73 isolates were identified as 4 different *Clostridium* species as well as 7 isolates of *Paeniclostridium sordellii*. The abundance of Clostridia species varied between host species (Fig 3), with just 11% of all Clostridia isolated being from canine faecal samples. *Clostridium perfringens* dominated the Clostridia populations within the feline gut accounting for 89% of all Clostridia isolated from feline faeces.

There was little coliform diversity observed in both canine and feline faecal samples but with high abundance (Fig 3). *Escherichia coli* accounted for 94% of all coliform bacteria isolated from canine faeces and 99% from feline faeces. *E. coli* were the most abundant species of bacteria isolated in this study with a total of 548, 45% of all isolates. This proportion was even higher in cats (50%), than dogs (41%).

There was a range of bacteria isolated from canine and feline faeces that were not specifically targeted through culture techniques. Other Gram-negative bacteria identified include *Bacteroides vulgatus* which was the most abundant species in this population (41%) followed by *Enterobacteriaceae* (31%). There was also variation in the Gram-positive populations within the canine and feline faecal culturome. *Dubosiella newyorkensis* was isolated 10 times in canine faeces, but not identified in feline faeces. A much higher abundance of *Collinsella* was isolated from feline faeces where 19 isolates were found to belong to four different species. In canines however, only 3 isolates of *Collinsella* were identified. A total of 122 isolates successfully identified via sequencing were revealed to be various species of Gram-positive cocci, 25 from canine faeces and 97 from feline faeces. *Streptococcus lutetiensis* was the most abundant of which, accounting for 53% of all Gram-positive cocci, and 11% of all feline faecal isolates identified. *Enterococcus* species were also more abundant in feline faeces (14 isolates) than canine faeces (7 isolates). In canine faeces, *Staphylococcus* was the most abundant genera of Gram-positive cocci (10 isolates) accounting for 43% of all Gram-positive cocci in canine faeces.

Across all culture conditions, 103 isolates were found that have not previously been cultured, 46 from canine and 57 from feline faeces. Only one of these previously uncultured isolates was found in both canine and feline faeces, uncultured bacterium clone J2-14, that was previously identified in the gastrointestinal tract of healthy dogs (Suchodolski *et al*., 2008).

### Microbiome analysis

The composition of the gut microbiome was significantly different between cats and dogs in this study when analysed using PERMANOVA on both V1-V2 (PERMANOVA F(1, 47) = 31.833, *p* =0.01) and V4 (PERMANOVA (F(1, 48) = 45.299, *p* =0.01) reads. The relative abundance of the resulting taxonomic assignments was visualised at the genus level to assess the difference in gut microbiome composition between host species. The composition of the gut microbiome varied both between host species and depending on the 16S rRNA hypervariable region analysed.

The bacterial genera with the highest relative abundance also varied between host species (Fig 4). The genus with the highest relative abundance in this study was *Prevotella* (20% of V4 reads and 16% of V1-V2 reads on average), which was more abundant in cats (27% of V4 reads and 21% of V1-V2 reads) than in dogs (12% of V4 reads and 11% of V1-V2 reads). There was also higher relative abundance of *Megamonas* in the feline faecal samples (4% of V4 and 11% of V1-V2 reads) than in canine faecal samples (<1% of V4 and 4% of V1-V2 reads). *Holdemanella* and *Clostridium* also had higher relative abundance in feline faecal samples (*Holdemanella* accounting for 5% of V4 reads and 1% of V1-V2 reads, and *Clostridium* for 3% of V4 reads and 2% of V1-V2 reads) than in canine faecal samples (*Holdemanella* accounting for <1% of V4 reads and <1% of V1-V2 reads, and *Clostridium* for <1% of V4 reads and <1% of V1-V2 reads). Within the V4 dataset, *Sutterella* had a much higher relative abundance in cats than dogs (12% and 1% of reads respectively), whereas the reverse was true for *Parasutterella* (<1% of reads in cats and 13% in dogs). Canine faecal samples also had a higher relative abundance of *Allobaculum* and *Lactoacillus* (5% and 10% of V4 read and 8% and 7% of V1-V2 reads respectively). Dogs also had a higher relative abundance of *Bifidobacterium* when analysing the V1-V2 reads (4%) compared to cats (1%). *Fusobacterium* was found to have a similar relative abundance both in cats and dogs and between sequencing region (7% of V4 reads and 6% of V1-V2 reads in cats, and 5% of V4 reads and 4% of V1-V2 reads in dogs).

**Figure 4.**
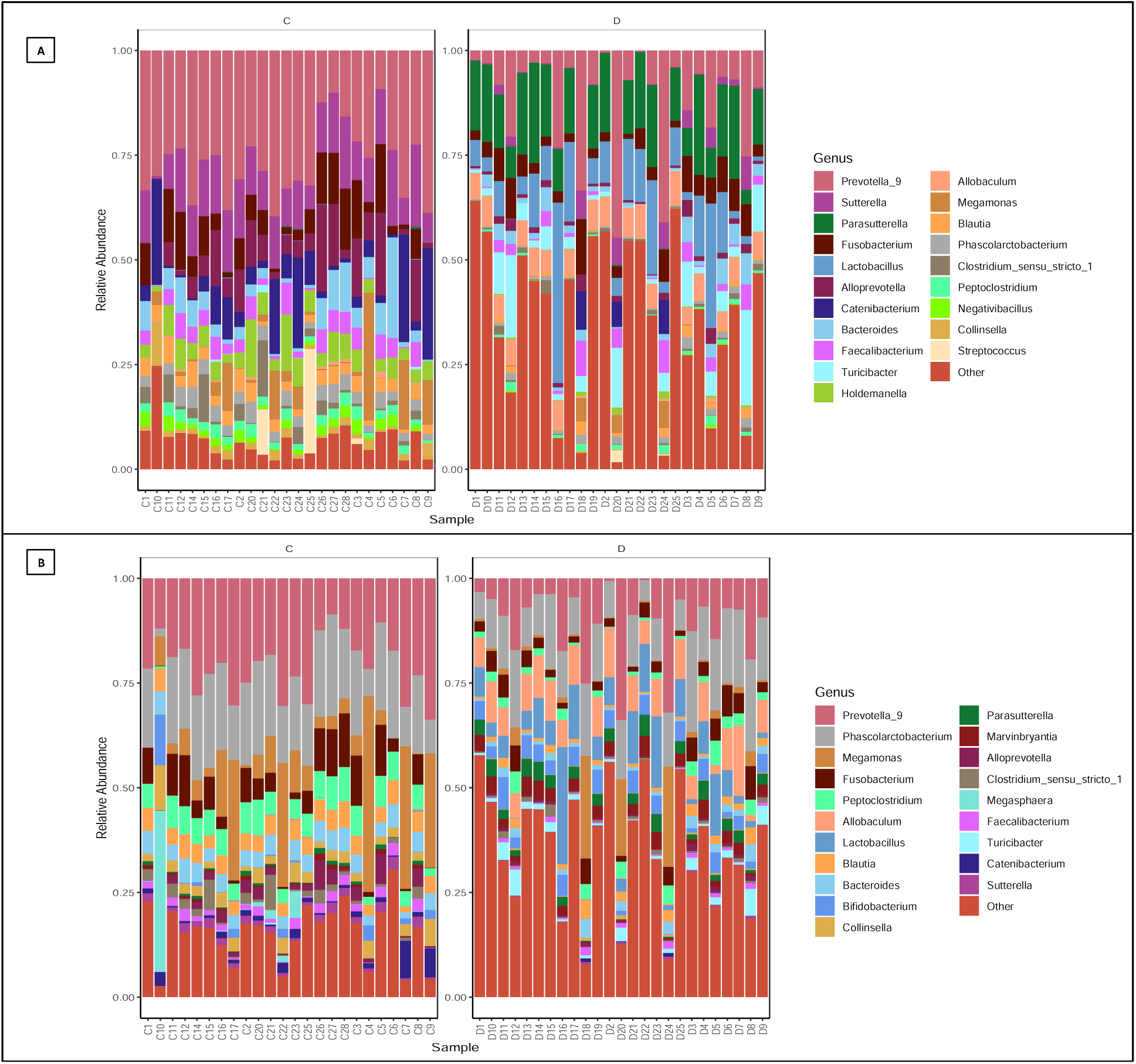
Relative abundance of bacterial genera identified in the canine and feline faecal microbiome. A) Bacterial genera identified using the V4 hypervariable region of the 16S rRNA gene and B) bacterial genera identified using the V1-V2 hypervariable region of the 16S rRNA gene. Figures are split according to host species C representing cats and D representing dogs and each vertical bar represents an individual sample. Bacterial genera are arranged in order of abundance highest to lowest. “Other” represents the sum of all genera that were not in the top twenty most abundant.

The composition of the canine and feline gut microbiome was assessed using alpha diversity measures of the Shannon diversity index (Fig 5A, Fig 5C) and Simpson diversity index (Fig 5B, Fig 5D). Dogs were seen to have higher alpha diversity on average when assessing the V1-V2 reads (Fig 5C, Fig 5D). However, this difference was much less notable when assessing the V4 reads (Fig 5A, Fig 5B). The median alpha diversity did not vary greatly between cats and dogs, but the interquartile ranges were larger in feline faecal samples representing much higher variability in alpha diversity than observed in canines, particularly when using the Shannon diversity index. Interestingly, when using the Simpson diversity index the differences seen between cats and dogs varies. Within the V4 dataset (Fig 5B) the median and upper-quartile of alpha diversity measures was higher in cats than in dogs, but the opposite was true for the V1-V2 reads (Fig 5D).

**Figure 5.**
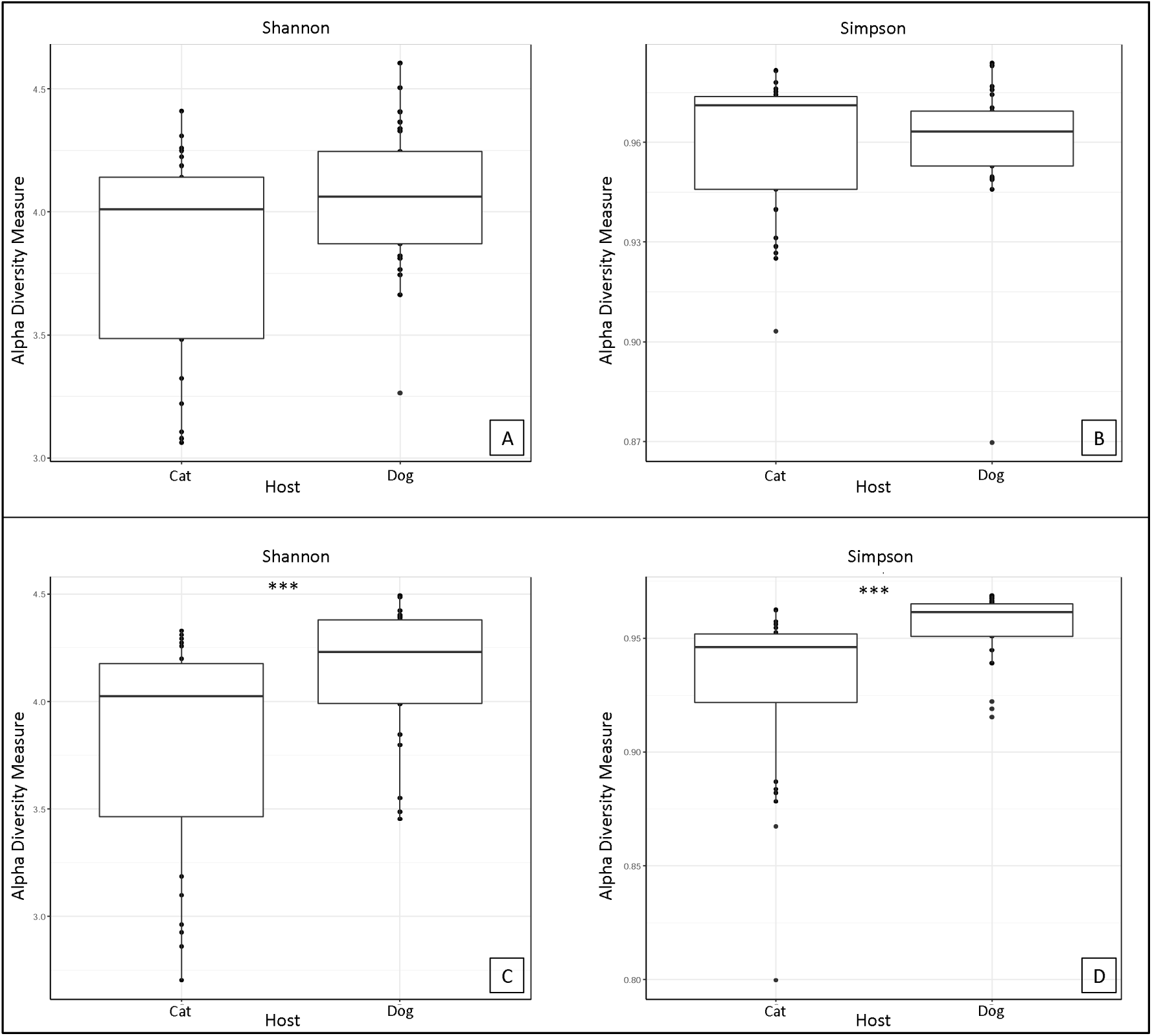
Alpha diversity of the canine and feline faecal microbiome measured using the Shannon and Simpson diversity indices. Boxes show the variation in alpha diversity between individuals of each host species (Cat or Dog). A) Shannon diversity of the V4 dataset, B) Simpson diversity of the V4 dataset, C) Shannon diversity of the V1-V2 dataset, and D) Simpson diversity of the V1-V2 dataset. Within each box the central bold line represents the median value from each data group, while the upper and lower lines of the box represent the upper and lower quartile respectively. Vertical lines extend to the minimum and maximum values within 1.5 times the interquartile range of each group. Asterisks represent statistically significant difference in alpha diversity between host species (Wilcoxon-Mann-Whitney test p < 0.01).

Bray-Curtis dissimilarity analysis (Fig 6 A, B) showed that a large proportion of the variation within the composition of the canine and feline gut microbiome can be attributed to host species. No overlap is seen between the composition of the canine and feline faecal samples and samples are seen to cluster together based on host species (cat or dog) in this study. This distinct grouping can also be observed using PLSDA analysis which again shows no overlap between host species (Fig 6 C, D).

**Figure 6.**
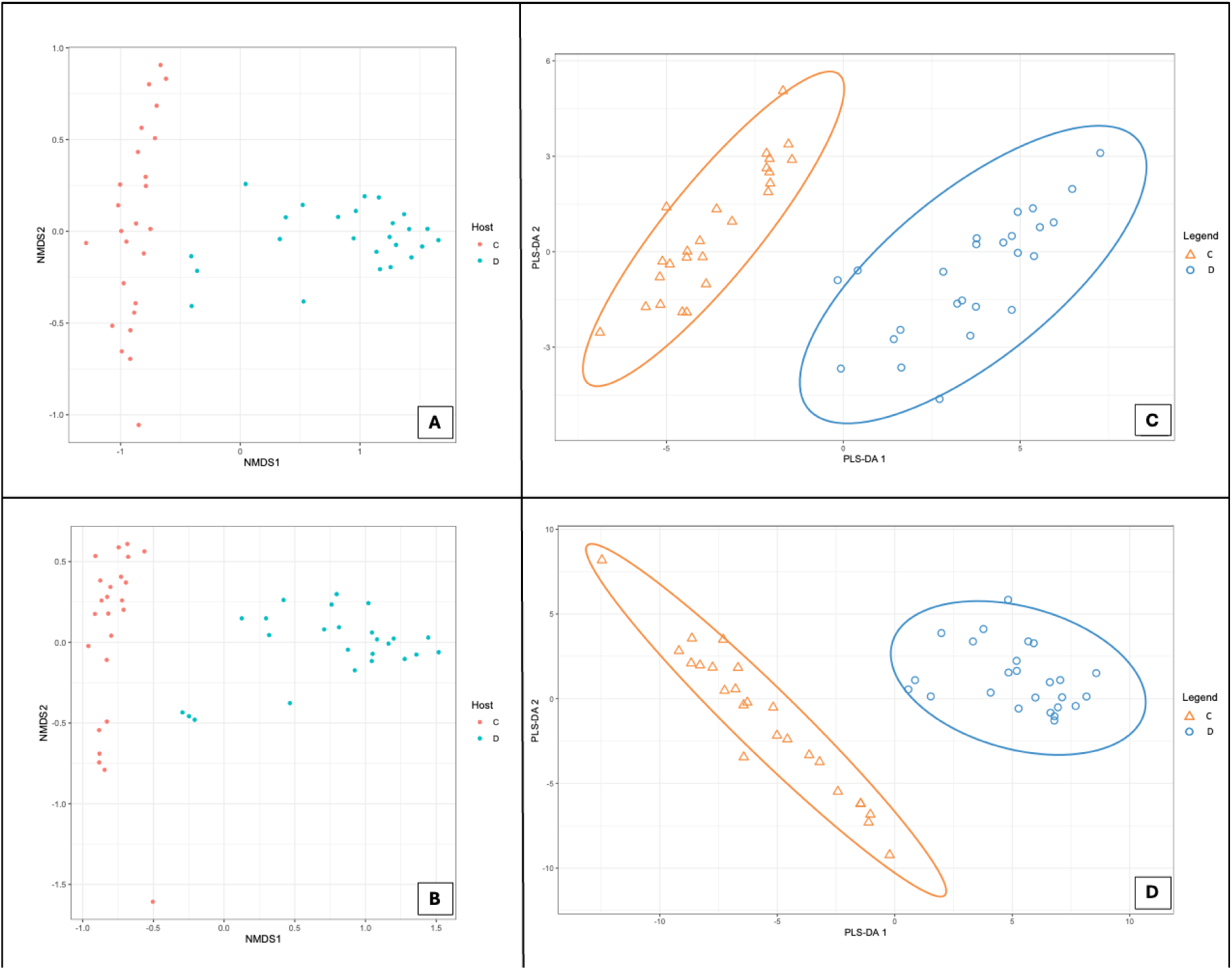
Beta diversity of the canine and feline faecal microbiome using Bray-Curtis measure of dissimilarity (A, B) and PLSDA analysis (C, D) showing the variation in microbiome composition between host species (in the legend C represents cats and D represents dogs). A) and C) represent analysis output of the V4 reads and B) and D) the output of the V1-V2 reads.

Following PLSDA analysis each bacterial genus present within the microbiome was assessed based on its contribution on component 1 (Fig 7) which accounts for 27% of the variation within the V4 dataset and 28% within the V1-V2 dataset. The top fifty most impactful genera vary based on hypervariable region used. The bacterial genera with the highest contribution to the variation within the V4 reads (Fig 7A) that were higher in abundance in feline faecal samples included *Sutterella, Holdemanella, Negativibacillus, Lachnoclostridium* and *Campylobacter*, whereas in canine faecal samples these bacterial genera were *Parasutterella, Allobaculum, Romboutsia, Lactobacillus* and *Dubosiella.* The bacterial genera with the highest contribution to the variation within the V1-V2 reads (Fig 7B) that were higher in abundance in feline faecal samples were *Campylobacter, Blautia, Sutterella, Lachnoclostridium* and *Holdemanella,* in canine faecal samples the most impactful genera were *Allobaculum, Eubacterium, Aldercreutzia, Faecalibaculum* and *Parasutterella*.

**Figure 7.**
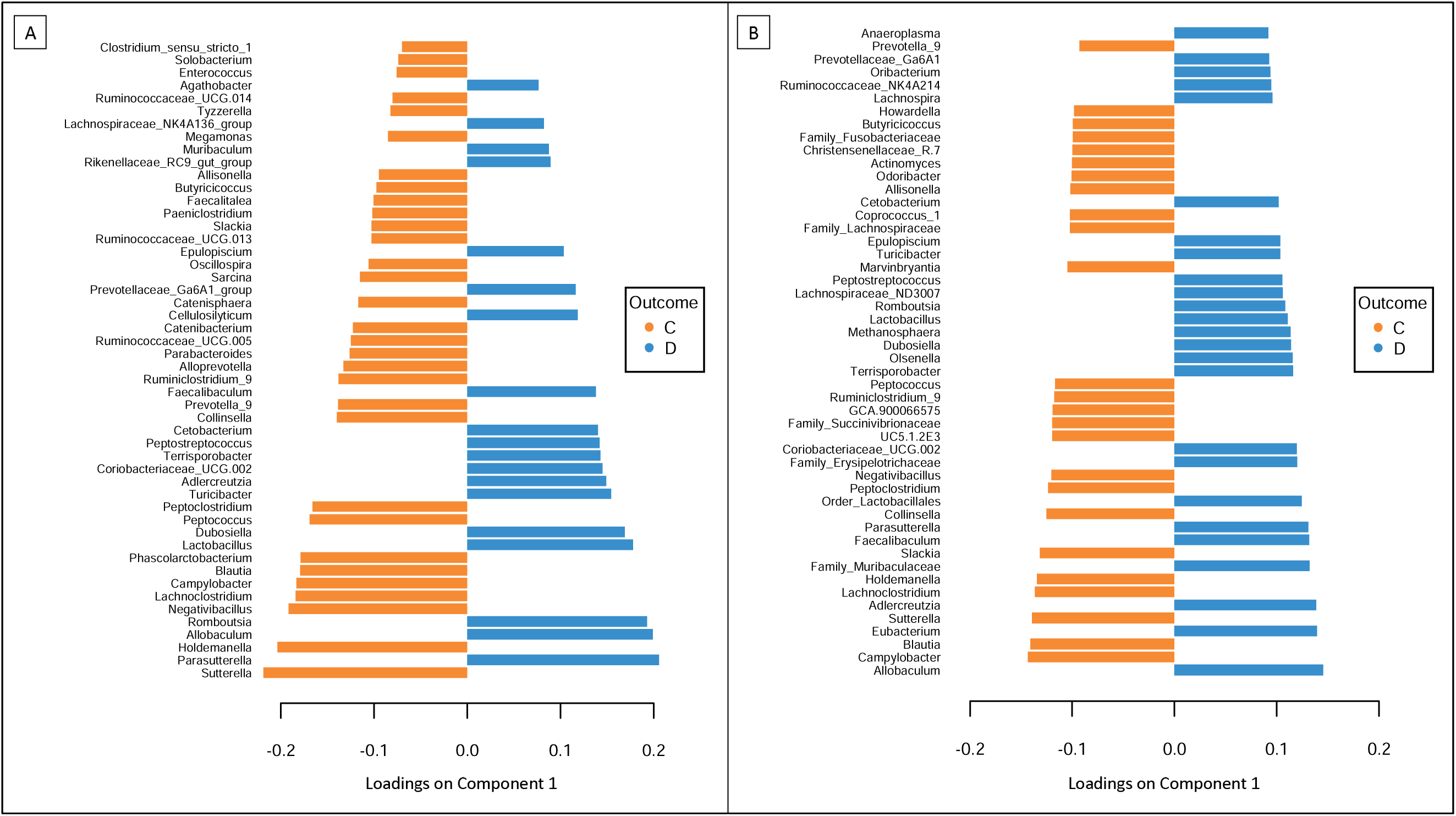
The contribution of the top fifty bacterial genera on the first component, with the most impactful genera ranked from the bottom to the top. A) Results obtained from the V4 reads, B) results obtained from the V1-V2 reads. Colour indicates the host species in which the bacterial genus is most abundant, orange bars represent cats (C) and blue represent dogs (D).

### Impact of 16S rRNA gene hypervariable region selection

At the genus level an additional 106 bacterial genera were identified when analysing the V1-V2 reads than the V4 reads. Opposingly, no genus was identified through analysis of the V4 reads that was not identified using the V1-V2 reads. A key difference between the V1-V2 and V4 dataset is that the V4 dataset was unable to identify any Bifidobacteria, whereas it was the genus with the tenth highest relative abundance in the V1-V2 reads (2.5% of reads on average). Other notable differences include the relative abundance of *Sutterella*, *Parasutterella*, *Phascolarctobacterium* and *Megamonas* between datasets. *Sutterella* and *Parasutterella* were the genera with second and third highest relative abundance in the V4 dataset (accounting for 6.8% and 6.7% of V4 reads on average), but twentieth and twelfth in the V1-V2 dataset (0.8% and 1.6% of V1-V2 reads) respectively. *Phascolarctobacterium* had the second highest relative abundance overall in the V1-V2 dataset (15.3% on average) as opposed to the V4 dataset (2% of reads on average). *Megamonas* had the third highest relative abundance in the V1-V2 dataset (7.2% of reads on average) but the thirteenth in the V4 dataset (2.4% on average).

## Discussion

### Diversity of the canine and feline gut microbiome and culturome

When assessing the presumptive abundances of the target microbial populations in this study, canine faecal samples consistently harboured higher microbial loads. However, it has previously been reported that the microbial load of the colon, for which faecal samples are most representative, falls within the same range for cats and dogs (Mentula et al., 2005; Suchodolski, 2011a; Suchodolski, 2011b). This high degree of inter-individual variability has been seen in the feline gut microbiome previously (Deusch et al., 2015). However, Handl et al., (2011) found that there were less inter-individual differences in bacterial abundance isolated from feline faeces than canine faeces. Therefore, it remains unclear whether this level of inter-individual variation is common across the feline gut microbiome.

When assessing the alpha diversity following analysis of Illumina amplicon sequencing data in the current study, cats and dogs did have similar alpha diversity when assessing the V4 reads but there was a much higher level of variability seen within the feline faecal samples than canine (Fig 5). It has also previously been seen that cats have a higher alpha diversity within their gut microbiome than dogs (Jha et al., 2020). When assessing the V1-V2 reads there was a significant difference between the mean Shannon and Simpson index. This may be, at least in part, due to the higher number of bacterial genera identified using the V1-V2 reads compared to V4 reads. When using the Shannon diversity index (Fig 5A and 5C) there was a bigger interquartile range for the feline faecal samples suggesting more variability in alpha diversity. Interestingly, a previous study carried out on pet cats and dogs found that cats consistently had significantly higher alpha diversity than dogs (Jha et al., 2020). Similar results were obtained by Handl et al., (2011) who also used Shannon diversity to measure the alpha diversity of the canine and feline gut microbiome and found that cats had higher alpha diversity scores. When assessing Simpsons diversity (Fig 5B and 5D), the values obtained from cats and dogs also showed some variation when assessing the V1-V2 reads with a higher value being seen in dogs. Previous work, however, has found the opposite of this to be true with a higher Simpsons index being found in cats than dogs (Handl et al., 2011). It is unclear why the cats in this current study had lower alpha diversity scores than in previous studies. Most probably this is due to differences in processing methodology and data filtering but also could reflect that these cats are an indoor colony.

The beta diversity varied between cats and dogs. Using Bray-Curtis measure of dissimilarity there was no overlap between canine and feline faecal samples with individual samples clustering distinctly based on host species (Fig 6A, Fig 6B). Similar findings were observed when using supervised measures of Beta diversity such as PLSDA (Fig 6C, Fig 6D), which also show no overlap in microbiome composition between host species.

### Composition of the canine and feline faecal culturome and microbiome

The composition of the canine and feline faecal culturome and microbiome were significantly different. There was variation observed between many components of the microbiome, including the target genera of interest. This highlights the importance of including culturomics when carrying out microbiome studies, as some of this diversity would have been missed through sequencing alone.

Perhaps one of the more unexpected findings of the current study is the very low prevalence and relative abundance of *Lactobacillus* in the feline faecal samples analysed both via culturomics and microbiome analysis. Only a single isolate of *L. johnsonii* was isolated from feline faeces via culturomics and found at a very low relative abundance within the microbiome data, being absent entirely from the majority of samples. This is a surprising finding as Lactobacilli have previously been suggested as one of the most abundant genera in the feline gut (Ritchie *et al.,* 2008) and many isolates were successfully cultivated on the Lactobacilli selective agar used in this study, but sequencing analysis revealed the majority of these did not belong to the *Lactobacillus* genera. *Lactobacillus* was either absent from feline faeces when analysing microbiome data or was found at extremely low relative abundances that would not suggest *Lactobacillus* is a genuine member of the feline gut microbiome. Opposingly, within the microbiome data, *Lactobacillus* was the fourth most abundant genus identified in the canine gut when assessing the V1-V2 reads. The cats included in this study were all indoor cats which have previously been seen to have a lower abundance of Lactobacilli than outdoor cats (Ganz *et al.,* 2022; Tay *et al.,* 2020) and could account for the lack of Lactobacilli isolated in this study.

Lactobacilli are commonly administered probiotic strains in veterinary practices, that are considered widely beneficial to host health across species including cats and dogs. Two of the species of *Lactobacillus* isolated in this study via culturomics are commonly used probiotics in canine and feline nutrition; *Lactobacillus acidophilus* (Schmitz and Suchodolski, 2016) and *Lactobacillus animalis* (Biagi *et al*., 2007). Interestingly, *L. johnsonii*, which was the second most abundant bacterial species isolated from canine faeces, has previously been used as a canine-origin probiotic (Kumar *et al*., 2017) and so it is unsurprising to find high abundances in a healthy canine cohort. Kumar *et al*., also found that the canine-origin conferred more benefits to the canine host than one of dairy-origin which reinforces the need for host-specific probiotics, further highlighting the need to differentiate between the important members of the canine and feline gut microbiome. Other abundant Lactobacilli isolated from canine faeces included *L. reuteri*, which is also considered probiotic bacteria in canine nutrition (Tanprasertsuk *et al*., 2021). The abundance and diversity of Lactobacilli isolated here support the essential role Lactobacilli play in maintaining a healthy canine gut and bring to light the large compositional differences between the faecal culturome of cats and dogs.

Canine faecal samples also had higher relative abundances of Bifidobacteria than feline faecal samples within the microbiome data, with more Bifidobacteria also being isolated via culturomics. Previously, the reverse of this has been found to be true with feline faeces having a higher abundance and prevalence of Bifidobacteria than canines (Alessandri et al., 2020b; Jha *et al.,* 2020). In fact, Bifidobacteria was not found in nine feline faecal samples out of the 24 included in the current study when assessed using the V1-V2 reads and was not identified by the V4 reads. Similar to Lactobacilli, this is unexpected as Bifidobacteria are also thought to play an important role in mammalian gut health and are commonly administered as probiotics.

The abundance of Clostridia isolated and identified in this study was much higher in feline faeces than in canine faeces. An increase in Clostridia is known to be an effect of a diet higher in protein (Bermingham et al., 2017) which could be one of the reasons for this as feline diets often have a higher protein content. The most abundant Clostridia species isolated in this study was *Clostridium perfringens*, a common inhabitant of the gastrointestinal (GI) tract of mammals (Rahman et al., 2012). While it is largely considered a pathogenic species of *Clostridium*, it is commonly isolated from the GI tract of both healthy and diseased dogs (Garcia-Mazcorro and Minamoto, 2013). According to unpublished data discussed in Marks et al., (2011) the prevalence of *C. perfringens* in healthy cats was lower than that of dogs. This is the opposite of the findings in this study where *C. perfringens* was isolated from 76% of cats and only 16% of dogs, as opposed to 43-63% of cats and 80% of dogs in previous findings by Marks et al., (2011). While both studies adopted culture-based approaches, the scale of the unpublished study is unclear.

The higher relative abundance of Clostridiales in the feline gut microbiome has previously been reported (Ganz et al., 2022), and is likely due to a higher protein intake favouring these protein degrading genera.

Within the canine and particularly within the feline faecal microbiome, there were a selection of bacterial genera that include GI pathogens in humans and other animals. This includes Clostridiale genera such as *Campylobacter, Clostridium, Paeniclostridium, Peptoclostridium and Acinitobacter as well as Escherichia/Shigella*. *Campylobacter* is one of the leading causes of foodborne diseases in humans (Epps et al., 2013) but is well established as part of the healthy canine gut microbiome (Thépault et al., 2020). Dogs had a much higher abundance of *Campylobacter* in both previous work and the current study. Similarly, *Acinetobacter* was also identified in the healthy cohort of animals included in this study, this genus includes well documented pathogenic species (Guatam et al., 2022). This highlights the need to successfully characterise the gut microbiome composition specific to each host species and determine the function of microbial strains in the host species, rather than relying on data from other mammals.

Through the various methods of data exploration employed in this study, the following list of bacterial genera can be interpreted as the key genera driving the variation seen between the composition of the canine and feline gut microbiome. Within these significant bacterial genera, those with a higher relative abundance in cats were *Prevotella 9, Alloprevotella, Sutterella, Holdemanella, Negativibcillus, Lachnoclostridium, Campylobacter, Faecalibacterium, Catenibacterium, Megamonas, Peptoclostridium, Phascolarctobacterium, Blautia, Ruminococcaceae UCG-005, Peptococcus, Erysipelatoclostridium, Anaerobiospirillum, Oscillispira, Slackia,* and *Collinsella.* The bacterial genera driving this variation that had a higher relative abundance in dogs these were: *Parasutterella, Allobaculum, Romboutsia, Dubosiella, Eubacterium, Aldercreutzia, Faecalibaculum, Fusobacterium, Turicibacter, Cetobacterium, ParaBacteroides, Lachnospira, Anaerovibrio, Peptostreptococcus, Lactobacillus and Bifidobacterium.* These variations in the key members of the gut microbiome considered to be beneficial or even crucial to the health of one host but less important and even absent in the other, truly highlights the significant differences between the gut microbiome in cats and dogs. Therefore, for correct treatment of GI related disorders and any of the plethora of aspects of host health in which the gut microbiome plays a key role, it is paramount that cats and dogs are considered entirely separate in order to achieve optimum health.

### Selection of 16S rRNA hypervariable region has a significant impact on the outcomes of companion animal gut microbiome analysis

The selection of 16S rRNA hypervariable region for the analysis of the canine and feline gut microbiome proved to have a significant impact on the results obtained in the current study. Significant differences between the average alpha diversity indices were only highlighted when analysing the V1-V2 reads. This suggests that the diversity captured by assessing the V4 reads did not provide sufficient taxonomic assignments in order to elucidate this difference as the V1-V2 reads were able to capture all of the taxonomic assignments made by the V4 reads but with the addition of 106 bacterial genera. Therefore, in order to successfully characterise the differences between the canine and feline gut microbiome, the optimum hypervariable region must be selected.

Hypervariable region selection also significantly impacted the observed composition of the canine and feline gut microbiome. There were over one hundred bacterial genera identified by the V1-V2 region that the V4 region was unable to identify which could result in misleading results and misinterpretation of the microbiome. In fact, within these genera that were only identified by the V1-V2 reads, five were seen to be impactful on the differences observed between the canine and feline gut microbiome yet would not have been highlighted when assessing the V4 reads alone. *Bifidobacterium* was included within these five genera. Bifidobacteria are a key component of the mammalian gut microbiome and were identified in both cats and dogs in this study when assessing the V1-V2 reads but *Bifidobacterium* was not identified by the V4 reads. This phenomenon of underrepresentation of Bifidobacteria in sequencing studies is one that has previously been reported (Hill *et al*., 2010; Palmer *et al.,* 2007; Walker *et al.,* 2015). This highlights a key issue for gut microbiome researchers as the poor level of detection of Bifidobacteria may significantly impact results as Bifidobacteria are known to play a key role in a healthy gut microbiome. Also among the genera not identified by the V4 reads, were very commonly isolated and well characterised bacteria including *Eschericha/Shigella*, *Staphylococcus, Roseburia, Helicobacter, Acinetobacter*, and *Viellonella*. It is established that the most accurate hypervariable region varies between sample type (Chakravorty et al., 2007, Bukin et al., 2019, López-Aladid et al., 2023) with combinations of neighbouring hypervariable regions often resulting in the most taxonomically accurate results (Bukin et al., 2019, López-Aladid et al., 2023).

## Conclusions

This study aimed at exploring the diversity and composition of the canine and feline gut microbiome and elucidating host-specific variation. This was achieved through a combined approach of culturomics and microbiome analysis. This study shows clear evidence of host-specific variation in both the composition and the diversity of the canine and feline gut microbiome. The combined approach of culturomics and microbiome analysis allowed for the isolation and identification of more members of the companion animal gut microbiome than would be achieved through one method alone. While microbiome analysis was able to identify the majority of organisms within this study, culturomics was better able to distinguish between species of the same genera providing more context to the microbiome data and also uncovered a population of previously uncultured bacteria that would not be identified. The impact of the 16S rRNA gene hypervariable region selection is also highlighted by this study with the V1-V2 region being able to identify 106 additional bacterial genera and uncover greater diversity within the faecal samples than the V4 region. This study highlights key considerations for microbiome researchers as well as furthering current understanding of what defines a healthy gut microbiome in cats and dogs. From this work it is clear that cats and dogs need to receive host-specific veterinary care in order to ensure optimal health for companion animals as their microbiomes are distinct and diverse.

## Author contributions

**Laura Chatterley**: methodology, data curation, investigation, formal analysis, visualization, project administration, resources, writing – original draft, writing – review and editing. **Zoe Lonsdale:** methodology, visualization, project administration, supervision, writing – review and editing. **Julie Croft:** methodology, visualization, resources, project administration, supervision, writing – review and editing. **Laura Carvel-Miller:** methodology, writing – review and editing. **Luisa Orsini:** investigation, methodology, resources and data curation. **Stephen Kissane:** investigation, methodology, resources and data curation. **Gregory C. A. Amos:** conceptualization, methodology, data curation, investigation, supervision, funding acquisition, visualization, project administration, resources, writing – original draft, writing – review and editing. **Anthony Hilton**: conceptualization, methodology, data curation, investigation, supervision, funding acquisition, visualization, project administration, resources, writing – original draft, writing – review and editing.

## Ethical Approval

This study was reviewed and approved by WALTHAM Animal Welfare and Ethical Review Body.

## Data availability

Sequenced reads are available under NCBI project XXXX.

